# Data-driven mathematical modeling of sensitive, resistant, and fibroblast interactions informs adaptive cisplatin scheduling in ovarian cancer

**DOI:** 10.64898/2026.12.21.775833

**Authors:** Adriana Del Pino Herrera, Amelia L. Lehel, Kyle E. Adams, Helen Moore, Meghan C. Ferrall-Fairbanks

## Abstract

Ovarian cancer is the fifth-deadliest cancer in women in the US with 1 in 6 patients dying within the first 3 months of diagnosis. Standard of care involves surgery, targeted therapies, and platinum-based chemotherapies delivered at the maximum tolerated dose (MTD), which kills treatment-sensitive cells, allowing resistant clones to dominate. As a result, resistant disease emerges contributing to recurrence in up to 80% of ovarian cancer patients. Mathematical oncology leverages population dynamics models of tumor ecology to determine alternative treatment schedules. Instead of MTDs, lower doses with treatment holidays can be used to control overall tumor size, while allowing sensitive cells to outcompete resistant cells. The effectiveness of this treatment strategy for ovarian cancer remains unresolved due to the lack of models explaining sensitive and resistant interactions and the difficulty of complex model parameterization. In this work, we developed ovarian cancer mathematical models using data collected *in vitro* from the Tyk-nu ovarian cancer cell line with both cisplatin-sensitive and cisplatin-resistant phenotype varieties, which were then cultured *in vitro* under no-treatment, cisplatin-treated, mono-culture, and co-culture conditions. These different datasets were then used to parameterize multiple candidate mathematical models with different structures. Bayesian information criterion was used to select the most-parsimonious model structures. Parameter sensitivity and identifiability analyses were used to determine the most-influential parameters that could be estimated from data, which were re-estimated using the most-parsimonious model structure and all of the data. The final model was used to test novel treatment schedules on growth dynamics, which were evaluated by ability to delay dominance of resistant populations, reduction in average daily drug dose, and speed at which the total population approached the system’s carrying capacity. Adaptive therapy schedules were able to delay resistance dominance and average daily drug dosages compared to MTD. While able to delay resistance, certain schedules still allowed population growth, highlighting the potential benefit of adaptive therapy regimens and the importance of determining treatment threshold selection for optimizing efficacy for personalizing ovarian cancer treatments.

## INTRODUCTION

Ovarian cancer is the fifth-deadliest cancer in women in the US with diagnosis often occurring at late stages, resulting in 1 in 6 patients dying of their disease within 3 months of diagnosis.^1^ Ovarian cancer is characterized by its unremarkable symptoms resulting in 54% of patients being diagnosed with late stage disease and an expected 31.5% 5-year survival rate.^2^ Standard of care involves surgical resection followed by adjuvant chemotherapy using a platinum-based drug delivered at the maximum tolerated dose (MTD).^3^ Use of these therapies results in tumor size reduction initially in most patients; however, resistant clones present in the tumor cell population eventually dominate and tumor size increases. After first-line therapies, up to 80% of patients develop recurrence, after which limited therapeutic options are available, underscoring the need for new approaches to delay the development of resistance.^4^ Targeted therapies such as PARP inhibitors (PARPis) have also been used as maintenance therapy following platinum-based chemotherapies; while successful in patients with BRCA1 and/or BRCA2 mutations, 40% of all patients also develop recurrence and resistance to PARPis.^5,6^ Therefore, identifying which therapies should be used for different tumor conditions allows clinicians opportunities to personalize therapy and delay the dominance of treatment-resistance, ultimately prolonging the life expectancy of these patients.

Mathematical oncology is a field that uses mathematical models to replicate tumor progression and treatment response, and to test *in silico* the effectiveness of proposed treatment schedules and drug doses. Ordinary differential equations (ODE)-based models can be parameterized using patient or *in vitro* data, and numerous treatment regimens can be simulated for different patient cohorts.^7,8^ Evolutionary-based approaches such as adaptive therapy (AT) incorporate the cost of resistance, which assumes that treatment-resistant cells have a lower growth rate compared to their sensitive counterparts, in the absence of treatment.^9–11^ Therefore, AT uses lower doses and/or treatment breaks to facilitate sensitive cells outcompeting treatment-resistant cells in the tumor cell population.

AT therapy has been successfully applied in a clinical trial for metastatic prostate cancer, with overall tumor burden was estimated by a blood biomarker, prostate specific antigen (PSA).^12,13^ In this clinical trial, therapy was delivered at the MTD until PSA was at least 50% lower than the baseline; therapy was resumed with PSA rose to the baseline again. Ongoing clinical trials using these evolutionary-based approaches for melanoma (NCT3543969) and resistant late-stage ovarian cancer (NCT0508556) could bolster the potential impact of AT if they prove to be similarly successful.^14,15^ Several mathematical models have been developed to study ovarian cancer progression and adaptive therapy treatment effectiveness;^16–19^ however, most have been parameterized using total tumor burden or total cell count measurements rather than resistance cell type. These approaches have not fully disentangled treatment-sensitive and treatment-resistant interactions and their role in growth dynamics of ovarian cancer cells, which may limit the translational potential. Additionally, all of these models fail to account for the effects of the tumor microenvironment (TME). In ovarian cancer, the TME is known to influence disease progression and therapeutic resistance. We investigated this phenomenon at a system-level and identified biomarkers and cellular components that contribute to resistance. Fibroblasts (and fibroblast-associated markers such as NNMT) were highly expressed in resistant ovarian cancer samples compared to sensitive samples or healthy ovarian tissue.^20^ In the presence of ovarian cancer cells, fibroblasts are known to undergo phenotypic transitions into cancer-associated fibroblasts (CAFs) which have been shown to promote tumor growth and evade the effects of cancer treatment.^21–23^ However, the effects of CAFs on longitudinal ovarian cancer growth has not yet been explored and could affect the efficacy of AT.

In this work, we developed an *in vitro* mathematical model describing the growth of cisplatin-sensitive and cisplatin-resistant ovarian cancer cells, the effects of treatment, and components of the tumor microenvironment, especially fibroblasts. Longitudinal cell counts of Tyk-nu cisplatin-sensitive (Tyk-nu, sensitive) and cisplatin-resistant (Tyk-nu cp.r, resistant) cell populations were measured *in vitro* under no-treatment and cisplatin-treated conditions, and as mono-cultures and co-cultures (both sensitive and resistant cells). Different mathematical modeling terms were fit to data, with logistic growth being the most-parsimonious model in the no-treatment condition and nonlinear time-dependent treatment terms giving the best fit in treated settings. Sensitivity analysis was used to determine the most-influential parameters, with identifiable influential parameters re-estimated using data from all conditions together. The final model was constructed using the simplest, most-identifiable structure able to capture sensitive and resistant population interactions under no-treatment and cisplatin-treated conditions using dynamics inferred solely from *in vitro* data without literature-derived parameters. AT treatment simulations for a 21-day cycle of cisplatin showed that only certain schedules and thresholds delayed resistance dominance for the entire cycle and reduced average cisplatin treatment dosages from a continuous treatment approach at the MTD. This indicated that AT effectiveness depends on the regimen conditions and population growth threshold at which cisplatin dosages were adjusted. When the fibroblast population was incorporated, however, sensitive and resistant populations showed slower growth rates with a major and larger effect on sensitive cells. With fibroblasts present, none of the tested AT regimens were able to delay resistance dominance for the 21-day treatment cycle. This suggests that AT with cisplatin alone is not sufficient to delay resistance in the presence of fibroblasts, and additional treatments may be necessary to delay the onset of resistance in ovarian cancer.

## RESULTS

### Time-dependent Nonlinear Hill Term Captures Cell Killing Due to Cisplatin Treatment of Logistic-Growth Sensitive and Resistant Ovarian Cancer Cells *in vitro*

In the setting of mono-culture no-treatment condition, Bayesian information criterion (BIC) selected logistic growth as the model that best described sensitive cell growth dynamics for Tyk-nu cells (**Figure 1A**). Due to the increased complexity of generalized logistic models (3 parameters for generalized logistic vs 2 parameters for logistic) and the minor difference between BIC values for the two growth models (7.283 lower for the logistic model for Tyk-nu cp.r) when evaluating cisplatin-resistant cell populations, resistant cells were also assumed to grow in a logistic manner. Fitted model parameters and BIC values are reported in **Supplementary Table S1**.

**Figure 1.**
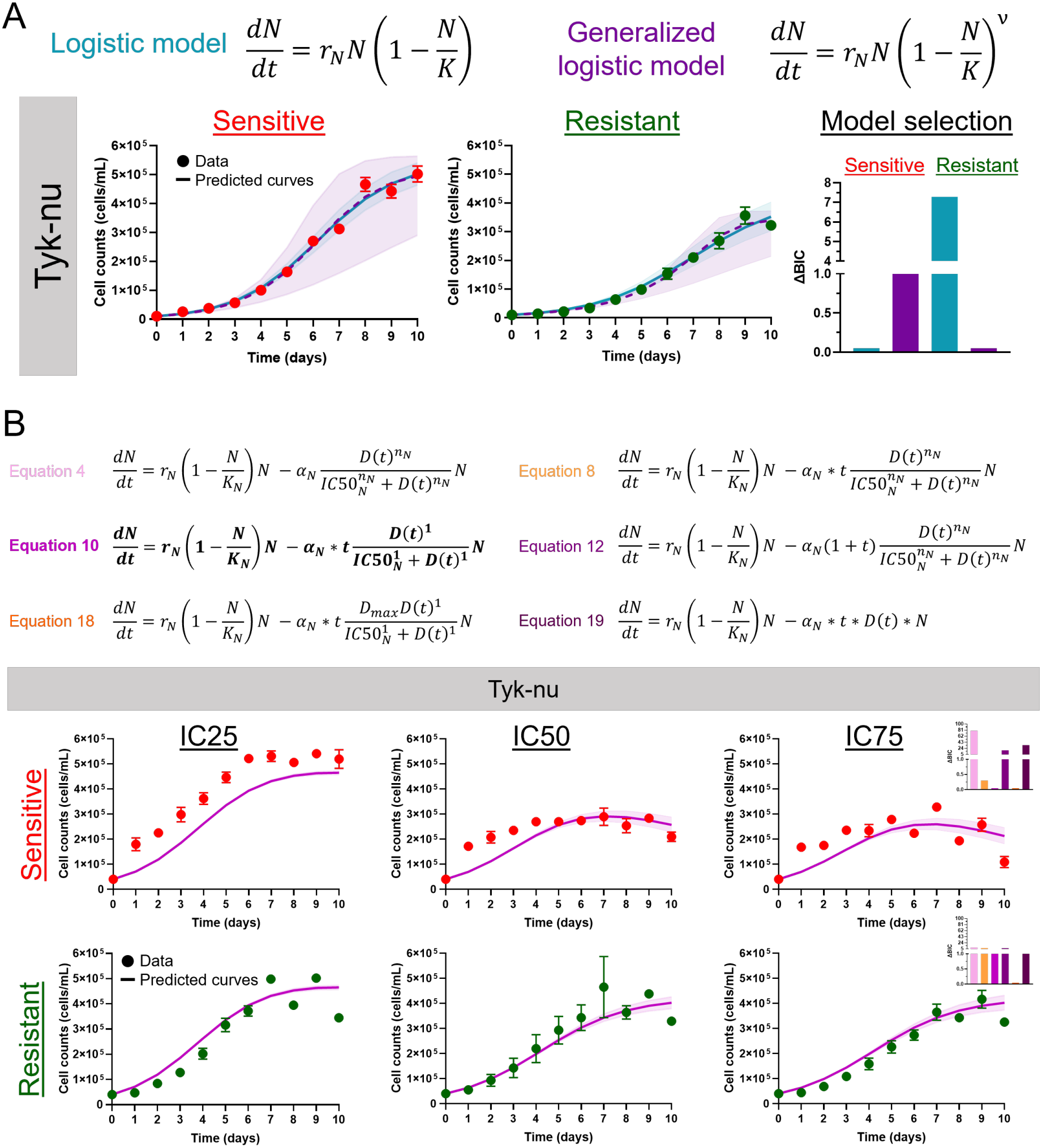
No-treatment and cisplatin-treated mono-culture dynamics for sensitive and cisplatin-resistant populations of the Tyk-nu ovarian cancer cell line. Points and bars show the mean and the standard deviation of cell counts (n=3 replicates). The solid lines are the predicted model curves, and the bands show the fits of the model for the 95% CI of the parameters estimated. BIC was calculated for model selection and reported as ΔBIC between models (for plotting purposes an artificial ΔBIC=0.05 was given to the most parsimonious model instead of ΔBIC=0). (A) Under no-treatment, logistic growth models were the most parsimonious for sensitive populations while generalized logistic models resulted in a slightly improved fit for cisplatin-resistant populations. (B) Non-linear time-dependent Hill-terms without Hill coefficients (Equation 10) fit were the most parsimonious for Tyk-nu sensitive and cisplatin-resistant populations treated at different cisplatin concentrations. Only the curve and 95% CI was shown for the most parsimonious model.

To collect treated mono-culture data, the long-term inhibitory concentrations (IC25, IC50, IC75) for the sensitive cell populations were determined using Cell Counting Kit-8 (CCK-8) assays as described on the Methods. Tyk-nu cells showed long-term IC25 = 0.12 µM, IC50 = 0.66 µM, and IC75 = 0.85 µM (**Supplementary Figure S1A**). Sensitive and resistant cells were exposed to these concentrations for 10 days and cell count data were collected. To fit different cisplatin-treated models to this dataset, the short-term or instantaneous IC50 was also determined for all cell populations (**Supplementary Figure S1B**). Tyk-nu cells showed an IC50 = 1.974 µM, and Tyk-nu cp.r cells showed an IC50 = 4.21 µM. This was used as the half-inhibitory concentration for models with Hill and Michaelis-Menten dynamics.

**Figure 1B** shows a few of the treated equations fit to sensitive and resistant populations. Equations 8, 10, 12, 18, and 19 contain a time-dependent component, where treatment effects increase with time. Equations 4, 8, 10 and 12 represent nonlinear treatment terms defined by the Hill function including a Hill shape coefficient (*n_N_*) which was set to 1 in Equation 10. Equation 18 represents a nonlinear treatment term with Michaelis-Menten dynamics, while Equation 19 represents a linear treatment term.

After fitting all the treated models to cisplatin-treated (under long-term IC25, IC50, and IC75) mono-culture data, models with nonlinear terms defined by the Hill equation as well as a time-dependent component, were identified as the most-parsimonious based on BIC values (**Figure 1B**, and **Supplementary Table S2**). Tyk-nu and Tyk-nu cp.r cells were best fit by the model defined by Equation 10, where only *α_N_* was parameterized using the mono-culture cisplatin-treated data. This model included a subtractive nonlinear Hill-term, where the shape parameter (Hill coefficient) was set to 1, and treatment was time-dependent. Adding time-dependency to the model allowed for drug efficacy to increase over time, which reflected the initial increase of the population and later decrease as drug exposure accumulated.

Once treatment equations were determined for each individual cell population in monoculture, Lotka-Volterra interactions were constructed with competition coefficients between sensitive and resistant populations equal to 1. The no-treatment and IC50 cisplatin-treated co-culture data was used to estimate the shared carrying capacity, *K_s_*_ℎ*ared*_ (**Figure 2A**, and **Supplementary Table S3**). After determining final model structure and initial parameterization, we used all the data at the same time to re-parameterize the most-influential and identifiable parameters. We hypothesized that this would result in improved model fits compared to using subsets of the data to estimate only certain parameters while leaving others fixed. Initially, structural identifiability was used to test whether the 5 parameters (*r_S_*, *K_s_*_ℎ*ared*_, *α_S_*, *r_R_*, and *α_R_*) in the Tyk-nu model could be identifiable using all the *in vitro* datasets. Structural identifiability showed that the total parameter sets for the Tyk-nu co-culture model (excluding the *IC*50, since these are intrinsic to the cells) were neither locally nor globally identifiable (data not shown). Sensitivity analysis was then run to determine the most-influential parameters informing which ones to re-parameterize with all the data. The no-treatment and cisplatin-treated conditions for the Tyk-nu model showed that the most-influential parameters were: *K_s_*_ℎ*ared*_, *r_R_*, *r_S_*, *R*_0_, *S*_0_, and *α_S_* (**Figure 2B**). This indicates that the growth rates and initial concentrations for the sensitive and resistant cells are the parameters that can result in the largest change of the total population for the Tyk-nu model at day 10. Interaction plots showing co-variability of pairs of influential parameters highlighted that high parameter values of two influential parameters result in increased total population sizes (**Supplementary Figure S2**). These results agree with the rank ordering of the most-influential parameters from sensitivity analysis.

**Figure 2.**
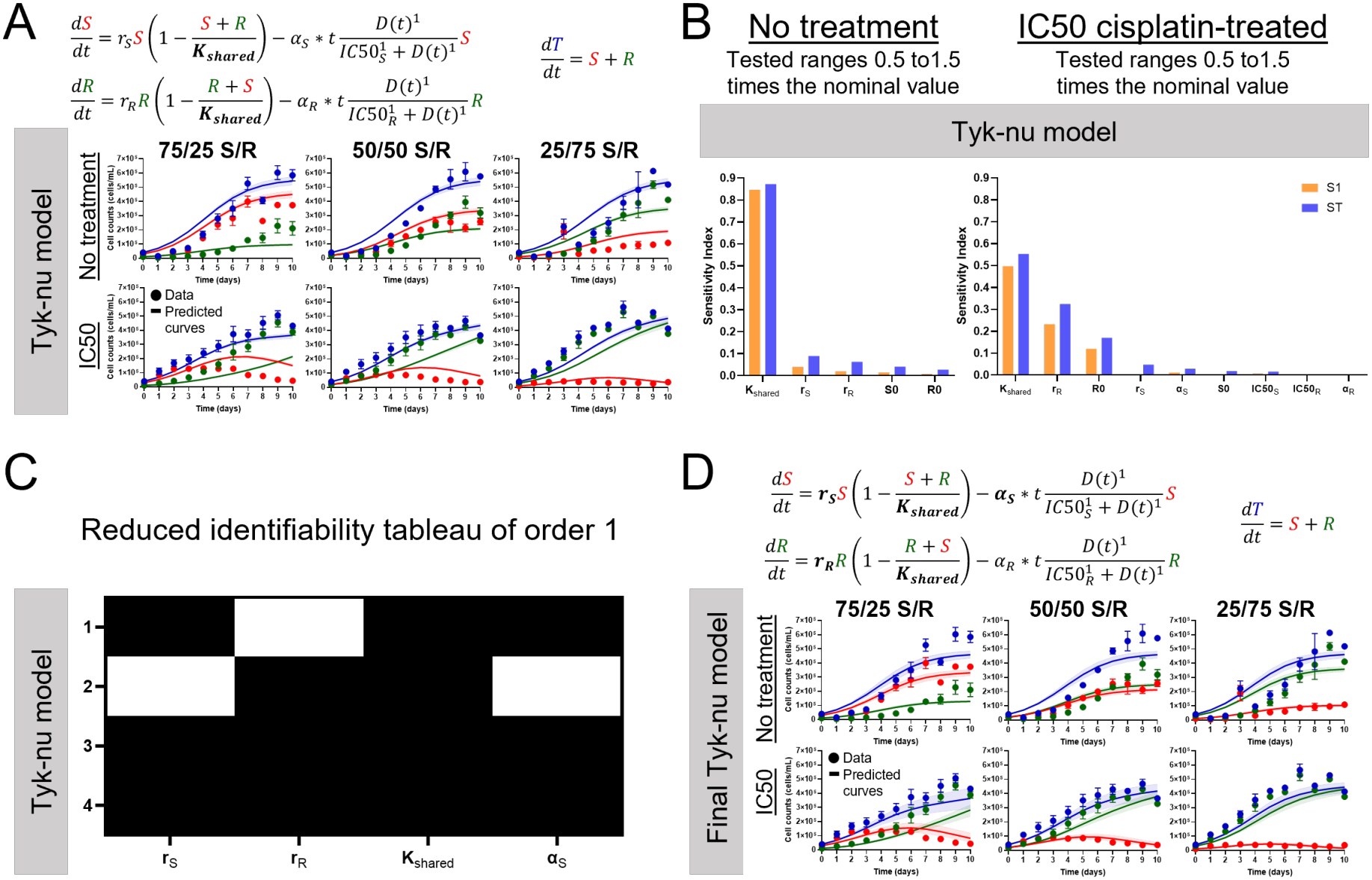
Parameterization of most sensitive and identifiable parameters using all the *in vitro* data resulted in the most parsimonious model. (A) Parameterization of shared carrying capacity only using the co-culture no treatment and cisplatin-treated data (BIC = 8976.15). Points and bars show the mean and the standard deviation of cell counts (n=3 replicates). The solid lines are the predicted model curves, and the bands show the fits of the model for the 95% CI of the *K_s_*_ℎ*ared*_ estimated. (B) Sensitivity analysis using Sobol indices for no treatment and IC50 cisplatin-treated conditions tested for all parameters at ranges between 50% and 150% from the nominal values and 100,000 base samples. The bar plots show all the parameters used in the model under each treatment condition ordered from most influential to least influential on the population size (composed of sensitive and resistant cells) based on the total-order Sobol’ sensitivity index. (C) Identifiability analysis of top 4 most sensitive parameters (*r_S_*,α*_S_*,*K_s_*_ℎ*ared*_,*r_R_*) showing global structural identifiability. (D) Re-estimation of most sensitive parameters using all data resulted in the most parsimonious model with the lowest BIC (BIC = 8796.06). Points and bars show the mean and the standard deviation of cell counts (n=3 replicates). The solid lines are the predicted model curves, and the bands show the fits of the model for the 95% CI of the new parameters estimated.

Structural identifiability was re-run for the Tyk-nu model only using the top 4 most-influential parameters (*r_S_*, *α_S_*, *K_s_*_ℎ*ared*_, and *r_R_*), keeping the other parameters fixed at their previously estimated value. In this reduced set, all four parameters were globally identifiable, while the addition of more parameters resulted in non-identifiable models. The reduced tableau in **Figure 2C** represents the independent equations (rows) and the parameters tested (columns). The white entries in a row indicate that the parameters in those columns were not present in the equation; the black entries indicate that there was a non-zero coefficient for that parameter. In this case, the four parameters were globally structurally identifiable. These four identifiable parameters were then re-parameterized using all the data (no-treatment and cisplatin-treated, mono-culture and co-culture), which resulted in the most-parsimonious co-culture models; the co-culture BIC for the Tyk-nu model system decreased to 8796.06 compared to 8976.15 after the initial fitting (**Figure 2D**, and **Supplementary Table S4**). Model and parameter uncertainty were evaluated calculating adjusted R^2^ values for each dataset and predicted curve and 95% confidence intervals (CIs) for each parameter (**Supplementary Figure S3**). For the Tyk-nu, adjusted R^2^ values for the final co-culture model showed that the model, on average, can explain 31% and 67% of the variability of the sensitive and resistant co-culture data, respectively (**Supplementary Figure S3A**). The re-estimated parameters also showed narrower 95% CIs compared to initial parameterization (**Supplementary Figure S3B**). These finalized models were used for *in silico* treatment simulations.

### Adaptive Therapy Regimens Result in Delay of Resistance Dominance Compared to MTD

Several treatment regimens were simulated using the final Tyk-nu model systems (**Figure 3** and **Supplementary Figure S4**), with a duration of 21 days to match a typical cisplatin treatment cycle. Initially, the cancer population was assumed to be composed by mostly sensitive cells and always contain some proportion of resistant cells present that would not respond to treatment. For the Tyk-nu model, the initial total population was set to 40,000 cells and different ratios of sensitive (S) to resistant (R) cells were simulated (75/25, 85/15, 95/5, and 99.9/0.1 S/R). Regimens were evaluated on (i) their success at delaying resistant cell dominance, (ii) reduction in the average daily cisplatin dose compared to the MTD schedule, and (iii) time to carrying capacity compared to the no-treatment 21-day simulations.

**Figure 3.**
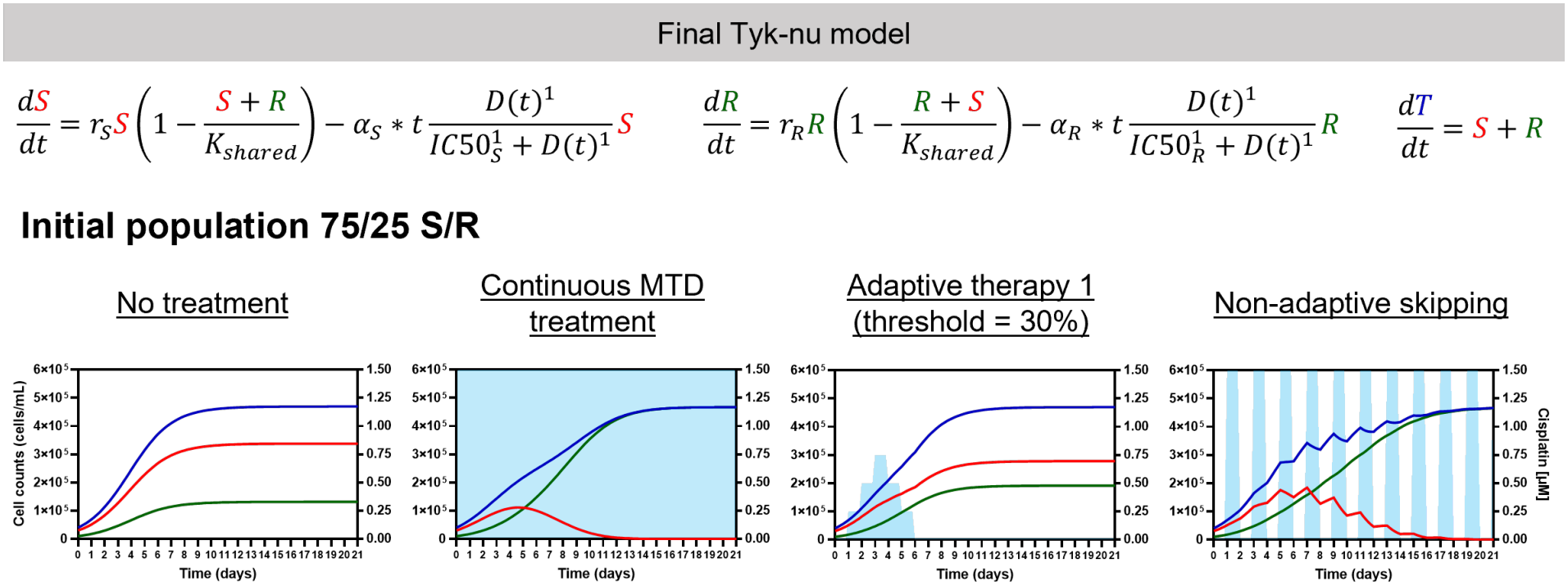
Adaptive therapy (AT) simulations for the Tyk-nu model system. Simulations ran for a population made up of an initial ratio of 75/25 sensitive-to-cisplatin-resistant cells and adaptive therapy treatment regimen as well as a non-adaptive bang-bang skipping regimen which were compared to no treatment and continuous cisplatin-treated at the MTD (1.5 μM). AT1 at a low population change threshold (30%) delay cisplatin-resistance dominance for the entire 21-day cycle and decrease average cisplatin daily dose to one-fourteenth (92% reduction) compared to the continuous MTD regimen, while delaying reaching carrying capacity by 1 day compared to the no treatment regimen. While a non-adaptive skipping regimen decreases average cisplatin daily dose in half compared to the continuous regimen, it is not able to delay resistance dominance for the entire 21-day cycle.

For the Tyk-nu model at initial sensitive to resistant population ratios of 75/25, AT1 (cisplatin changes allowed every 24-hours at total population changes of 30%) was able to delay cisplatin-resistance dominance, reduce daily average cisplatin doses by 92% compared to the continuous MTD regimen, and delay the system reaching carrying capacity by 1 day compared to the no-treatment regimen. Contrary to a bang-bang on/off schedule where resistant cells dominate in the population around day 7 and daily average cisplatin doses are only reduced by 50%, but reaching carrying capacity was delayed by 7 days compared to the no-treatment regimen (**Figure 3**). With regimens AT1 (threshold = 30%) as well as AT3 (threshold = 40%), sensitive cells always dominated in the population for the entire 21-day cycle at all sensitive to resistant initial population ratios simulated (75/25, 85/15, 95/5, 99.9/0.1 S/R) (**Supplementary Figure S4**). However, AT3 only caused a 14% reduction of average cisplatin daily dosages compared to the MTD regimen. Lower thresholds (25% and 35%) for both AT1 and AT3 resulted in cisplatin-resistance dominance in the population by around day 6, while higher thresholds (50% for both AT1 and AT3) prevented cisplatin-resistance dominance during the entire 21-day cycle, and reduced cisplatin doses by 50%, but the population reached carrying capacity at least 2 days faster (**Supplementary Figure S5**).

Meanwhile, AT2 at a high threshold (70%) allowed for sensitive cell dominance across the 21-day cycle for initial conditions with high percentage of sensitive cells (95/5 and 99.9/0.1 S/R) but delayed reaching carrying capacity by up to 5 days and reduced daily average cisplatin doses by at least 17% (**Supplementary Figure S4**). Lower thresholds (60%) resulted in earlier cisplatin-resistance dominance, while higher thresholds (75%) caused no drug to be given to the system and resulted in no-treatment population dynamics (**Supplementary Figure S5**). For this model, the no-adaptive bang-bang treatment schedule allowed for a better control of the population, where reaching carrying capacity was delayed by at least 7 days for the 75/25 and 85/25 S/R initial conditions or during the entire 21-day cycle for the 95/5 and 99.9/0.1 S/R initial conditions and daily cisplatin doses were decreased by 50%. However, resistance dominance was only able to be delayed for around 3 days under most initial sensitivity percentages.

### Fibroblast-Conditioned Media Decreases Sensitive and Resistant Tyk-nu Co-culture Growth *In Vitro*

After differentiation into Tyk-nu cancer-associated fibroblasts (TCAF) using cancer cell-conditioned media (see **Materials and Methods** and **Figure 4A**), longitudinal TCAF cell count data from *in vitro* cultures was collected under no-treatment and IC50 cisplatin-treated conditions. Data from both conditions was used to parameterize logistic growth curves, and showed that growth rates and carrying capacities under no-treatment and IC50 cisplatin-treated conditions are not significantly different (**Supplementary Figure S6**). Thus, data from both conditions was combined and a logistic growth curve was parameterized with a growth rate of 0.744 days^-1^ and a carrying capacity of 118 thousand cells/mL (**Figure 4B and Supplementary Table S6**). TCAF cells were also cultured in dishes that allowing collection of media containing signaling molecules released by the fibroblasts. This conditioned media was then used to culture Tyk-nu/Tyk-nu cp.r cells in co-culture under no-treatment and IC50 cisplatin-treated conditions. Longitudinal data from both treatment conditions was used to parameterize fibroblast effects (*β_S_* and *β_R_*) as well as fibroblast-mediated protection terms (*γ_S_* and *γ_R_*) described by Model A (Equation 22 and 23) or Model B (Equations 24 and 25) (**Figure 4C**). Different signs of *β_S_* and *β_R_* were also fit to the data since fibroblasts were assumed to either enhance or inhibit ovarian cancer cell growth. Only positive *β_S_* and *β_R_* terms (enhancement of cancer cell growth) on Model A were able to fit the co-culture Tyk-nu/Tyk-nu cp.r data whereas other signs resulted in no solutions to the fitting. However, for Model B all combinations of *β_S_* and *β_R_* term signs provided a solution with both positive terms being the most-parsimonious model across signs in Model B but also compared to Model A (**Supplementary Table S6**). Among the 95% CIs for parameters in the most-parsimonious Model B, the fibroblast-mediated cisplatin protection for cisplatin-resistant cells (*γ_R_*) has a wide confidence interval, indicating the uncertainty of the estimation of this parameter. Thus, sensitivity analysis was performed to determine the most-influential parameters and those that

**Figure 4.**
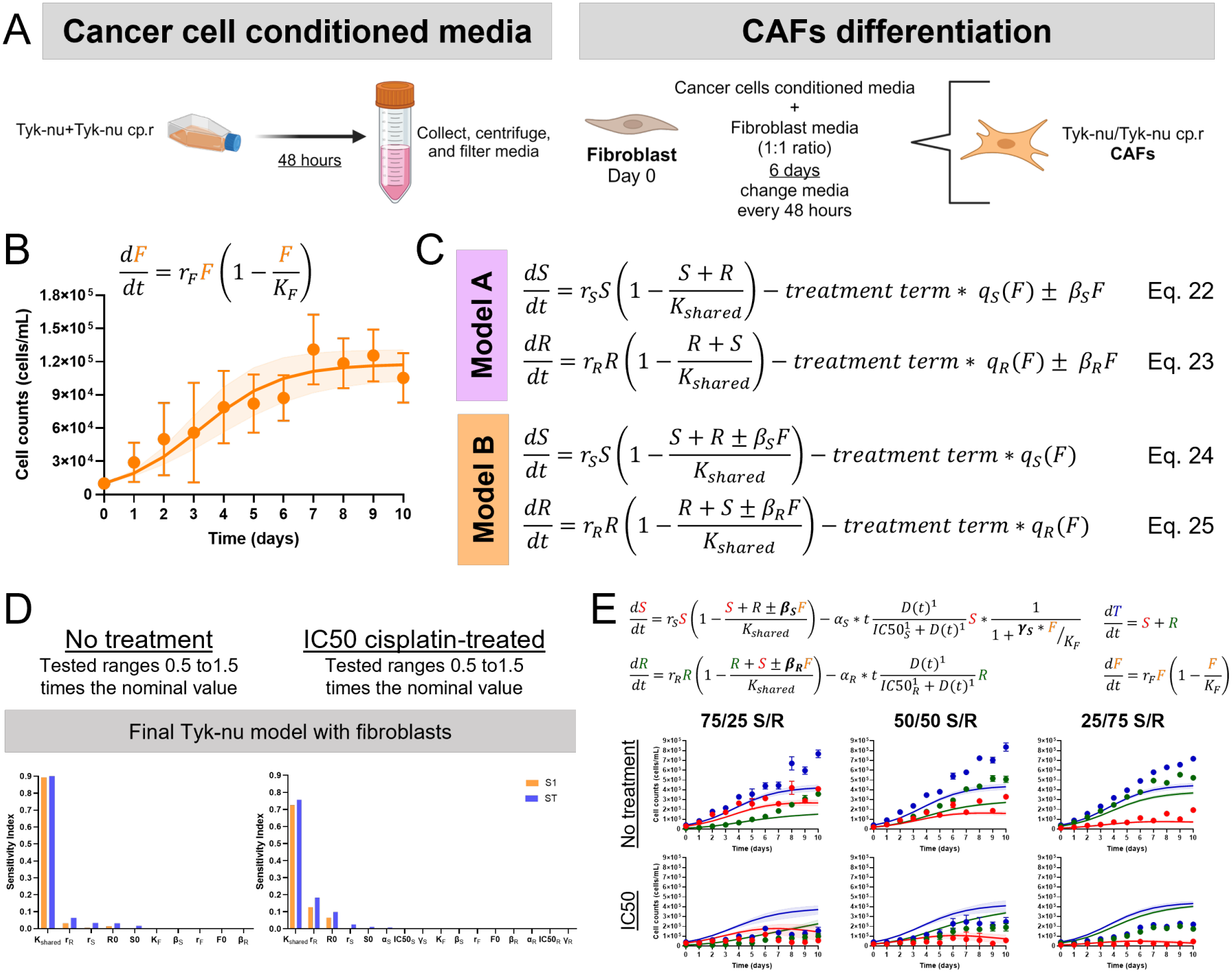
Incorporating the influence of cancer-associated fibroblasts (CAFs) in Tky-nu ovarian cancer population dynamic modeling. **(A)** Initially, Tyk-nu sensitive and cisplatin-resistant cell populations were seeded in mono- or co-culture and media from both clones was collected after a minimum of 48 hours in culture and combined in the same collection tube. Media was centrifuged at 3,200xg for 10 minutes and filtered prior to usage. CAF differentiation started from a KC02-44D hTERT population that was exposed to a 1:1 ratio of complete DMEM and cancer cell conditioned media for 6 days changing media every 48 hours, resulting in CAFs. **(B)** Parameterization of logistic growth curve for TCAF population with no-treatment and IC50 cisplatin-treated cell counts combined. Points and bars show the mean and the standard deviation of no treatment and IC50 cisplatin-treated cell counts (n=6 replicates). The solid lines are the predicted model curves, and the bands show the fits of the model for the 95% CI of the new parameters estimated. **(C)** Models used to fit no-treatment and IC50 cisplatin-treated longitudinal Tyk-nu/Tyk-nu cp.r co-culture data to identify fibroblasts effects on sensitive and cisplatin-resistant growth as well as fibroblast-mediated drug effects. For Tyk-nu/Tyk-nu cp.r co-culture data model B with both positive *β_S_* and *β_R_* terms was the most parsimonious. **(D)** Sensitivity analysis using Sobol’ indices for no-treatment and IC50 cisplatin-treated conditions tested for all parameters at ranges between 50% and 150% from the nominal values and 100,000 base samples. The bar plots show all the parameters used in the model under each treatment condition ordered from most influential to least influential on the population size (composed of sensitive and resistant cells) based on the total-order Sobol’ sensitivity index. **(E)** Simplest Tyk-nu model including fibroblast effects on sensitive and cisplatin-resistant cell growth and fibroblast-mediated cisplatin effects on sensitive cells parameterized using no-treatment and cisplatin-treated co-culture cell counts cultured in fibroblasts conditioned media. Points and bars show the mean and the standard deviation of cell counts (n=3 replicates). The solid lines are the predicted model curves, and the bands show the fits of the model for the 95% CI of the three parameters estimated.

IC50 cisplatin-treated conditions, the most-influential parameters based on the total-order Sobol’ sensitivity index are *K_s_*_ℎ*ared*_, *r_R_*, *r_S_*, *R*0, and *S*0, indicating that the carrying capacity, and the growth rates and initial conditions for sensitive and resistant cells, are still the most-influential parameters even in the presence of fibroblasts (**Figure 4D**). For the cisplatin-treated condition, fibroblast-mediated drug protection for the resistant cells (*γ_R_*) was the least influential parameter and thus could be fixed or frozen in the model. After fixing the fibroblast-mediated drug protection on resistant cells term, the terms *β_S_*, *β_R_*, and *γ_S_* were identifiable using the model structure as indicated in **Figure 4E** (**Supplementary Figure S7**). The sensitive and resistant co-culture data cultured in TCAF-conditioned media under no-treatment and IC50 cisplatin-treated conditions was then used to parameterize the 3 parameters explaining the effects of fibroblasts on these cancer cells. Both *β_S_* and *β_R_* remained positive, indicating that the crowding provided by the fibroblasts generally decreases the growth rate of both sensitive and resistant cells with a major effect on sensitive cells (**Figure 4E** and **Supplementary Table S7**).

The final Tyk-nu model including the effects of fibroblasts was then used to simulate outcomes from different treatment regimens under these microenvironmental pressures. Generally, ovarian cancer cells exposed to fibroblast-conditioned media showed a decrease in growth rate for both sensitive and resistant clones compared to those cultures under standard media conditions. Once again, simulations for a 21-day cycle at an initial 75/25 sensitive-to-resistant cell ratio were run since we wanted to evaluate a scenario with a larger resistant initial proportion (**Figure 5**). As seen in **Figure 3**, an AT schedule that increases cisplatin doses by 0.25 µM if the population increases by a certain threshold and decreases cisplatin dose by 0.25 µM if the population decreases or doesn’t increase by the defined threshold (AT1), was the one that allowed for resistance delay across the entire treatment period, and reduced average daily cisplatin dosages delivered to the system. Thus, this treatment regimen was also simulated using the model including TCAFs and results were compared to the model without TCAFs. In this case, TCAFs contributed to the crowding of sensitive and resistant cells, decreasing their growth rate with a major effect on sensitive cells as well as a fibroblast-mediated cisplatin protection effect on sensitive cells. Thus, AT effectiveness depended not only on the defined threshold but also on the microenvironmental pressures provided by the fibroblasts. For this model, even under no-treatment conditions, resistant cells dominated in the population by day 20 and the carrying capacity was reached after around 9 days. Under continuous treatment, resistant cells dominated in the population as early as 6.4 days and carrying capacity was reached at around 14 days, which was a few days later compared to the model without TCAFs. For this model, AT1 at a 50% threshold achieved the best outcomes. This regimen delayed resistance dominance by 11 days, reduced average cisplatin drug doses by one-twenty-second compared to continuous treatment, and the population didn’t reach carrying capacity until day 9. Similar to the model without TCAFs, a lower threshold (45%) resulted in resistant cells dominating earlier in the population, and while a larger threshold (65%) delayed resistance dominance for 2 more days compared to the optimal threshold (50%), it resulted in the population reaching carrying capacity earlier (**Supplementary Figure S8**). Without TCAFs, however, AT1 at a threshold of 30% prevented cisplatin-resistance dominance during the entire 21-day cycle. In this model, the presence of TCAFs challenges AT effectiveness by decreasing the growth of both sensitive and resistant cells with major effects on sensitive cells. Thus, AT effectiveness depends not only on the defined threshold but also on the microenvironmental pressures that fibroblasts cause to the system.

**Figure 5.**
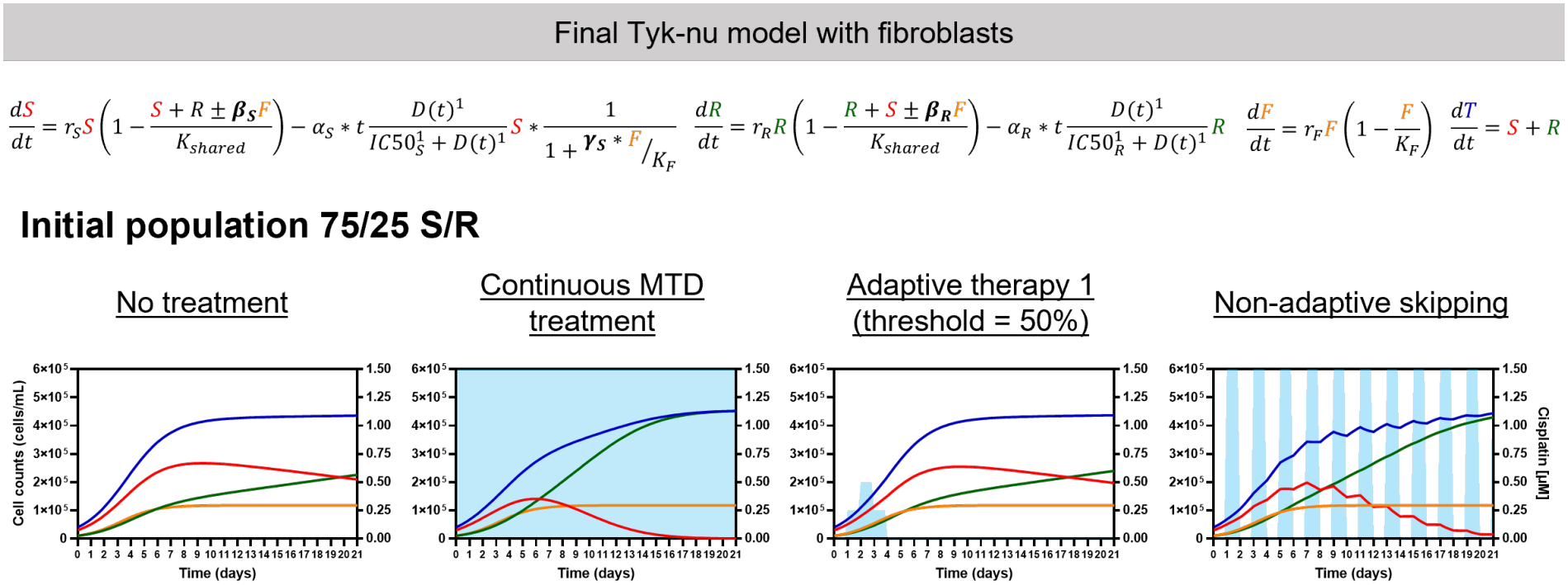
Fibroblasts interrupt effectiveness of adaptive therapy in controlling Tyk-nu ovarian cancer cell growth dynamics. For the model with fibroblasts, simulations we ran for a population made up of an initial ratio of 75/25 sensitive-to-cisplatin-resistant cells to consider a scenario with a large initial resistant proportion. The most effective adaptive therapy regimen previously identified (AT1) was simulated as well as a non-adaptive bang-bang skipping regimen where were compared to no treatment and continuous cisplatin-treated at the MTD (1.5 μM). In the presence of fibroblast, cisplatin-resistant cells dominate in the population at the end of the 21-day cycle for all the regimens even the no treatment regimen. AT1 that adjusts cisplatin dosages at population changes of 50% is able to delay resistance dominance by 11 days while non-adaptive skipping delays it by only around 2 days compared to the MTD condition, and both result in resistance dominance at the end of the cycle.

## DISCUSSION

Ovarian cancer remains the deadliest gynecological cancer due to the high rate of recurrence with up to 80% of patients experiencing recurrence after the first line of treatment and limited second-line treatment options.^4^ Current therapies assume that all cells in the tumor population will respond favorably to treatment and are treated at MTD.^24^ However, the high rate of recurrence seen in the clinic indicates that inherent resistant clones can influence if and how long a patient will respond to treatment.^4,5^ Thus, novel treatment schedules such as ATs are being explored with the intent of delivering therapies at different dosages and allowing for treatment breaks in a coordinated way to enable treatment-sensitive cells to re-populate before treating again, to prolong time to progression for patients.^10^

AT schedules for the treatment of ovarian cancer with chemotherapies and PARPis have previously been tested using parameterized models from total tumor size or cell counts from *in vivo* and *in vitro* models. These models show the effectiveness of AT schedules at delaying treatment-resistant cell dominance, controlling population growth, or reducing treatment delivered to the system, however they rely on assumptions about the interactions of sensitive and resistant cells to the treatment studied.^16–19,25^ Additionally, these models compile parameters obtained from different sources, including parameters estimated from *in vitro* data and literature-derived parameters which can result in unclear dynamics of population behaviors. In this paper, we present a simple mathematical model that is able to replicate the interactions between sensitive and resistant ovarian cancer cells as well as their interaction with fibroblasts. This model was fully parameterized using only *in vitro* data and used to simulate the effectiveness of different AT schedules.

The mono-cultures of sensitive and resistant cells *in vitro* were best fit by logistic growth models, due to the resource and space constraints. Cisplatin-treated sensitive and resistant cell counts were best fit by a nonlinear Hill treatment term as the most-parsimonious model. For sensitive and resistant Tyk-nu populations, a Hill coefficient equal to 1 was the most-parsimonious structure. This shows that nonlinear treatment effects provide the best fit for Tyk-nu ovarian cancer cells *in vitro*, in contrast with previously characterized ovarian cancer mathematical models that assume linear treatment and cell death effects.^9,16,17^. Time dependency of cisplatin-treatment allowed our model to increase treatment toxicity with prolonged drug exposure. This simple approach is effective when evaluating an initial treatment cycle. However, the time dependency will result in higher treatment effects the more cycles are evaluated. Therefore, a more complex model with more parameters such us a compartmental model or a coupled ODE model describing treatment effects will be required to simulate multiple consecutive cycles.^17^

The co-culture model structure was developed from the equations and parameters already estimated, assuming a 1:1 inter- and intra-species competition coefficients between sensitive and resistant cells and a shared carrying capacity.^26^ This model was then checked for parameter sensitivity and identifiability. The Tyk-nu model under no-treatment conditions increased the shared carrying capacity, as well as the sensitive cells’ growth rate (*K_s_*_ℎ*ared*_ and *r_S_*),resulting in the highest increase in the total population, whereas under cisplatin-treated conditions the shared carrying capacity and the growth rate of resistant cells (*K_s_*_ℎ*ared*_ and *r_R_*) are the most-influential parameters. This indicates that under no-treatment conditions, the outcome of the model relies heavily on the growth dynamics of sensitive cells, while under treatment, resistant cell dynamics dominate the outcome, since the sensitive cells are being suppressed by treatment. After re-parameterizing the most-influential parameters (*r_S_*, *α_S_*, *K_s_*_ℎ*ared*_, and *r_R_*) using all the datasets collected (mono-culture, co-culture, no-treatment, and cisplatin-treated datasets), the model fit resulted in larger R^2^ values meaning that the re-parameterization improved model fits.

The finalized sensitive and resistant Tyk-nu model was used to simulate different treatment schedules for 21 days, the length of a typical cisplatin treatment cycle.^27,28^ The results from AT schedules under different thresholds (defined as the change in total population growth from the previous time point to the current time point) were compared to no-treatment and MTD continuous treatment conditions. Regimens were considered effective if they delayed cisplatin-resistance dominance, decreased average daily cisplatin doses compared to MTD regimens, and if they delayed reaching carrying capacity of the system compared to no-treatment regimens. MTD at 1.5 µM was selected for these regimens, since it corresponds to the IC15 of cisplatin toxicity effects on a human kidney cell line, HK-2.^29^ The kidneys are considered the main organs damaged by cisplatin treatment. Post-treatment, ovarian cancer patients experience a 15-30% decline in kidney function that is often reversible during no-treatment periods.^30–32^ We selected concentrations corresponding to the IC15 in order to simulate this phenomenon.

Both AT1 and AT3 at low thresholds delayed cisplatin-resistance dominance for the entire duration of the 21-day cycle. These low thresholds reacted quickly to tumor growth and increased cisplatin doses during early population growth. Across regimens, the size of the Tyk-nu population at day 21 was nearly the same at most-initial sensitive/resistant proportions, thus regimens that delayed cisplatin-resistance dominance and delayed reaching the carrying capacity would be preferred. AT1 and AT3 delayed cisplatin-resistance dominance across the entire cycle and reduced cisplatin dose by at least 14%. AT2 delayed the total population reaching carrying capacity by around 5 days but resistant cells dominated in the populations with initial resistant proportions as little as 15%. Therefore, this regimen would only be effective for those patients with known high initial sensitivity percentages (over 85%), while AT1 would be more effective for patients with lower initial sensitivity percentages. Certain thresholds optimized the results based on the criteria defined in the Methods, including most-effective threshold at: (i) delaying resistant cell dominance, (ii) reducing average daily cisplatin dose delivered to the system compared to MTD regimens, and (iii) delaying reaching carrying capacity compared to a no-treatment regimen. This highlights the importance of understanding the population dynamics to determine the threshold at which cisplatin dose should be adjusted to provide the most-favorable results. Recent studies have emphasized how crucial threshold selection is when developing AT schedules and how the success of an AT regimen can be dependent on this choice. These studies also show that thresholds should also be adjusted between patient visits based on treatment response.^33,34^ After parameterizing a sensitive and resistant model and evaluating optimal AT schedules, we incorporated another cellular component that has a role in resistance development in ovarian cancer. Fibroblasts that transition into cancer-associated fibroblasts (CAFs) in the presence of ovarian cancer cells have been shown to promote resistance so these were incorporated in the sensitive-resistant Tyk-nu model developed.^20–23^ To do this, we differentiated CAFs from KC02-44D hTERT cells, a human endometrial stromal cell line. These endometrial fibroblast-like cells were exposed to cancer cell-conditioned media for a total of 7 days or until they were ready to passage, and longitudinal data from the TCAFs was collected. Due to space constraints, these cells were assumed to grow in a logistic manner; growth rates and carrying capacities were estimated using the no-treatment and IC50 cisplatin-treated data, since cisplatin didn’t affect TCAFs growth. The fibroblast population was then incorporated into the Tyk-nu mathematical models by assuming they interact with sensitive and resistant cells in a linear manner described by Model A (Equations 22 and 23), or that they affect the carrying capacity of the system as described by Model B (Equations 24 and 25). Additionally, we included a fibroblast-mediated cisplatin protection term in the models to capture both the effect of fibroblasts on the growth rate of the cancer cells as well as the effect on treatment response. After parameterization using both untreated and cisplatin-treated data and sensitivity analysis, ovarian cancer cells cultured in fibroblast-conditioned media showed that CAFs generally contribute to the crowding of the sensitive and resistant population *in vitro* decreasing their growth rate with major effects on sensitive cells. Additionally, fibroblasts were also shown to provide a drug protection effect for sensitive cells but not resistant cells, suggesting that fibroblasts increase naïve ovarian cancer resistance under treatment. Similar results have been shown under no-treatment conditions and in co-culture with fibroblasts. Ovarian cancer treatment-naïve cells result in slightly smaller tumors *in vivo* than when in mono-culture, whereas under treated conditions, ovarian cancer treatment-naïve cells in co-culture with fibroblasts result in larger tumors compared to ovarian cancer alone *in vivo*.^35^ Contrary to prior work indicating that fibroblasts or CAFs contribute to the growth rate of cancer cell populations,^36,37^ it is possible that the space constraints of our *in vitro* system could have led to our results showing that fibroblasts contribute to cell crowding in the system; thus different ovarian cancer cell concentrations or invasion assays could refine the results of our study. Additionally, our work could also be expanded by including the phenotypic plasticity of fibroblasts into CAFs. Our current model assumes that the fibroblast population has been phenotypically differentiated into CAFs, however this change could be measured *in vitro* by measuring the expression of more-aggressive fibroblast markers such as FAP or CD29,^38^ or by collecting additional growth data from the fibroblasts during this process.

Once model B was parameterized, it was used to simulate different treatment schedules to evaluate how CAFs impact evolutionary-based treatment strategies. For the Tyk-nu model system with TCAFs, while certain AT schedules were able to reduce average cisplatin doses, none delayed cisplatin-resistance dominance for the entire 21 days or controlled population growth, though this was accomplished in the model without CAFs. This indicated that AT alone would not be able to delay cisplatin-resistance dominance and that combination therapy would likely be necessary. Recent work focused on developing a CAF-targeted therapy by generating a NNMT inhibitor (a common fibroblast marker) that was shown to slow proliferation of ovarian cancer tumors *in vivo*.^39^ Therefore, a combination therapy including a platinum-based therapy and a targeted CAF inhibitor could show promising results leveraging AT regimens.

Overall, in this paper we have parameterized a mathematical model discerning the interactions of sensitive and resistant cells using a variety of datasets collected *in vitro*. We then used this model to test different AT strategies showing that AT effectiveness is conditional on the population change threshold at which cisplatin doses are adjusted throughout the treatment cycle. At the optimal threshold, resistance dominance is able to be delayed to the entirety of an initial 21-day cycle. An additional population known to contribute to resistance in cancer, fibroblasts, was then incorporated into the model showing a reduction of growth rates of both sensitive and resistant populations as well as a fibroblast-mediated drug protection effect on the sensitive cells.

When simulating AT schedules, the presence of fibroblasts resulted in resistant cells dominating at the end of the cycle, indicating that AT effectiveness is not only dependent on the defined threshold but also on presence of other cellular components that might contribute to resistance.

## METHODS

### CCK-8 Short- and Long-term Viability Analysis

Both short- and long-term inhibitory concentrations for all the cell populations were collected using CCK-8 viability assays (Dojindo). For short-term inhibitory concentrations, instantaneous inhibitory concentrations were used in the treatment terms of the mathematical model equations. To collect these, Tyk-nu and Tyk-nu cp.r cells were seeded individually at 40,000 cells/mL in triplicate in 96-well plates. Cells were allowed to attach to the plate for 24 hours and media was changed to different cisplatin concentrations ranging from 0-50 µM for sensitive cells and 0-150 µM for resistant cells. Cisplatin-treated medias were changed again after 48 hours and CCK-8 assays were run after 72 hours of cisplatin-treated media exposure. On measurement day, media was removed and a 1:10 ratio of CCK-8 reagent to media was added to the wells. After 2 hours, absorbance was measured at 450 nm using a plate reader, and viability percentages were acquired after background signal removal and normalization using the 0 µM control. Long-term inhibitory concentrations were collected for sensitive cell populations following the steps outlined but changing exposure times from 72 hours to 7 days to allow higher long-term cell viability appropriate for mathematical modeling parameterization.

### Mammalian Cell Culturing Under No-Treatment Conditions and Long-term Inhibitory Concentrations

Cisplatin-sensitive (Tyk-nu) and cisplatin-resistant (Tyk-nu cp.r) cells were purchased from the JCBR Cell Bank. Both Tyk-nu populations were cultured in Eagle’s minimum essential medium (EMEM) supplemented with 10% fetal bovine serum, 1% penicillin/streptomycin, and 1% L-glutamine (200mM). Every other passage, 1 µM of cisplatin dissolved in 1x phosphate-buffered saline (PBS) solution was added to Tyk-nu cp.r cells to maintain resistance. For cell counting purposes, sensitive and resistant cells were fluorescently labeled with Incucyte Nuclight Green and Red Lentivirus (4624 and 4625, respectively), using a multiplicity of infection of 4 and selected with 3 µg/mL of puromycin. Experiments were performed once a fluorescently stable population was acquired and expanded. All cell populations were kept under 14 passages for the duration of the experiment.

For all culture conditions, cells were seeded in triplicate in 24-well tissue culture-treated plates at a concentration of 40,000 cells/mL. Under no-treatment conditions, cells were passaged, allowed to attach to the plate for 24 hours, and imaged every day for 10 days, changing no-treatment media every 48 hours. Under cisplatin-treated conditions, cells were passaged and allowed to attach to the plate for 24 hours; media was changed to cisplatin-treated media at the IC25, IC50, or IC75 long-term inhibitory concentrations and cells were imaged every day for 10 days, changing cisplatin-treated media every 48 hours. Cells were cultured individually under no-treatment and 3 treatment conditions (long-term IC25, IC50, and IC75), as well as co-cultures of sensitive to resistant of 75/25, 50/50 and 25/75 under no-treatment and IC50 cisplatin-treated conditions.

### Reprogramming KC02-44D hTERT Cells to TCAFs and TCAF Cell-Conditioned Media Generation

To understand the effects of signaling molecules released by fibroblasts, ovarian cancer cells were exposed to fibroblast cell-conditioned media. Initially, KC02-44D hTERT cells, fibroblasts from endometrium tissue, were purchased from ATCC and culture as outlined by vendor’s protocols. Briefly, cells were cultured in Dulbecco’s modified Eagle medium (DMEM) supplemented with 10% fetal bovine serum, 1% penicillin/streptomycin, and 2% L-glutamine (200mM) until ready for passage. Cells were passaged and seeded at 60,000 cells/mL in a 100mm dish. KC02-44D hTERT fibroblasts were reprogrammed to cancer-associated fibroblasts following the steps described by Axemaker et al. (2024).^38^ Briefly, cancer cell-conditioned media from a maximum of 60-90% confluent Tyk-nu and Tyk-nu cp.r flasks in mono-culture was combined, spun down at 3,200g for 10 minutes and a 1:1 ratio of complete DMEM and cancer cell-conditioned media was added to the fibroblast dishes 24 hours after seeding. Media changes were repeated every 48 hours for a total of 7 days or until fibroblasts were ready for passage. At that point, fibroblasts were considered to have acquired CAF phenotypes and labeled TCAF after exposure to cancer cell-conditioned media from Tyk-nu and Tyk-nu cp.r cells. TCAFs were then passaged and seeded to collect two pieces of data of interest: (1) TCAFs were seeded in triplicate in 24-well tissue-culture treated plates at 30,000 cells/mL under no-treatment and the long-term IC50 of the cancer cells to collect longitudinal cell counts of the TCAFs, and (2) TCAFs were seeded at 40,000 cells/mL in dishes to collect TCAF-conditioned media.

For growth dynamic studies, TCAF cell counts were collected by initially removing media from 3 wells and adding a concentration of 5 μg/mL of Hoechst stain diluted in 1x PBS. After 30 minutes, the Hoechst solution was removed from the wells and complete DMEM media was added for imaging. Imaging was done using the DAPI channel every day for 10 days as outlined below. Each day three wells were stained and imaged in this way and then discarded.

TCAF-conditioned media was collected from the dishes every other day, spun down at 3,200g for 10 minutes and mixed with at a 1:1 ratio with complete EMEM, to use on Tyk-nu co-cultures. Tyk-nu/Tyk-nu cp.r cell-conditioned media as well as TCAF-conditioned media was stored in a 4°C fridge for a maximum of 7 days before usage.

### Mammalian Cell Culturing Under TCAF-Conditioned Media

Once TCAF-conditioned media was collected and sterile filtered, Tyk-nu and Tyk-nu cp.r co-cultures at different ratios (75/25, 50/50, and 25/75 S/R) were seeded at an initial density of 40,000 cells/mL in triplicate in 24-well tissue culture-treated plates. Cells were allowed to attach for 24 hours before media was changed to TCAF-conditioned media under no-treatment conditions or the long-term IC50 of the cancer cells. After 48 hours from seeding, cells were imaged every day for 10 days as outlined below, changing media every other day.

### Cell Imaging and Counting

Six images were collected per well using the ECHO Revolution with both TxRed and FITC channels to capture fluorescently-labeled cisplatin-sensitive (Tyk-nu) and cisplatin-resistant (Tyk-nu cp.r) cells, respectively. Cell counts were abstracted from images using open-source QuPath software. Initially, the size of 1 cell was measured using images from days 1-4. Then all the images from the TxRed and FITC channels separately were compiled and made into a QuPath project. The total area covered by the cells was recovered using thresholding between the background and the fluorescent cell image. Once the total area covered by the cells was collected, it was divided by the size of a single cell and cell counts were recorded. The counts for the 6 images taken per well were averaged and the number of cells in a well was estimated based on well and image size in units of cells/mL. The same image collection and analysis using the DAPI channel was used to collect TCAF cell counts based on Hoechst-stained images.

### Mathematical Modeling

The final mathematical model including sensitive and resistant cells interactions was selected by parameterizing different model structures in a stepwise fashion with different datasets collected and combining the most-parsimonious model structures. The final sensitive and resistant interaction model was evaluated for sensitivity and structural identifiability to determine the most-influential parameters and re-estimate those with all the datasets at once. Once the sensitive and resistant model was defined, the TCAF data was used to expand the model and include the effects of fibroblasts on the cancer cell populations. Steps for fitting the final model are outlined below:

#### No-treatment models

No-treatment mono-culture data was used to identify growth patterns of sensitive and resistant cell dynamics in vitro. Due to space constraints (size of the well), cells were assumed to grow in a logistic manner. Logistic (Equation 1) and generalized logistic (Equation 2) ODEs both assume linear density-dependence, where the growth rate of the population declines as the population N increases and were parameterized for this dataset using the equations:

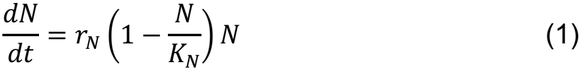

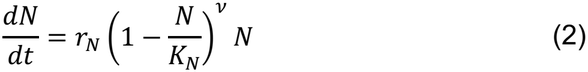

N(t) is the population size at time t, *r_N_* is the growth rate constant of the N population (in day^-1^), *K_N_* is the carrying capacity of the N population (cells/mL), and *ν* is a positive dimensionless shape parameter determining the curvature of growth.

#### Cisplatin-treated models

A variety of models describing treatment effects were also evaluated, which were fitted to the cisplatin-treated mono-culture data under three different long-term inhibitory concentrations (IC25, IC50, and IC75) all at once. These included concentration-dependent, nonlinear Hill-type treatment terms that could either inhibit proliferation by scaling the logistic growth term (multiplicative term, Equations 3, 7, 9, 11, 13, 15) or as an explicit loss term that subtracts cells proportional to the Hill function (subtractive term, Equations 4, 6, 8, 10, 12, 14, 16) with (Equations 5 and 6) or without (Equations 3, 4, 7 through 16) additional spontaneous cell death terms. Time-dependent treatment terms (Equations 7 through 20), where treatment effects intensified over time, were also evaluated, as were Michaelis-Menten effects (Equations 17 and 18). While treatment effects were assumed to be nonlinear, two linear multiplicative and additive terms were also evaluated (Equations 19 and 20).

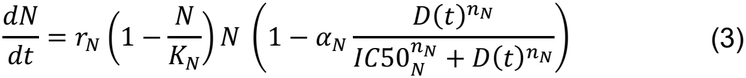

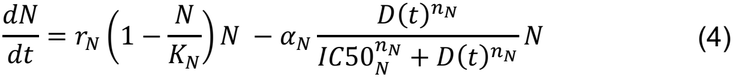

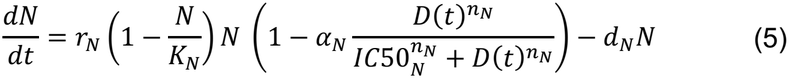

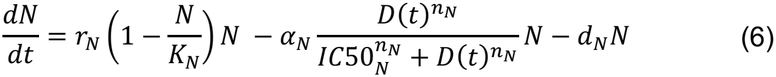

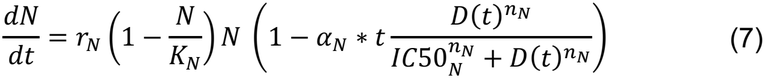

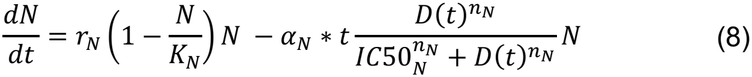

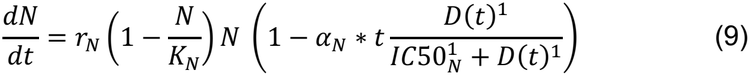

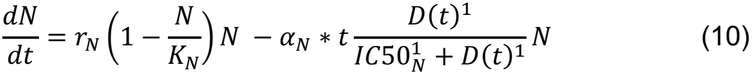

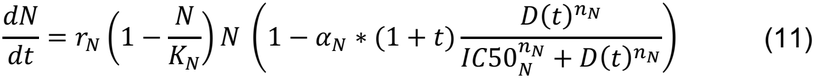

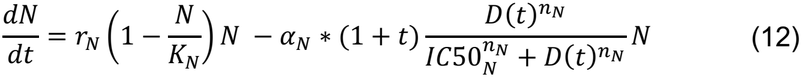

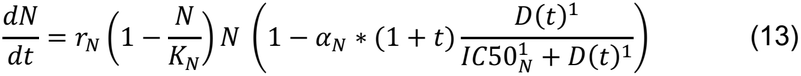

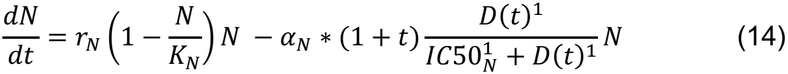

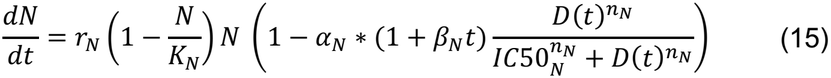

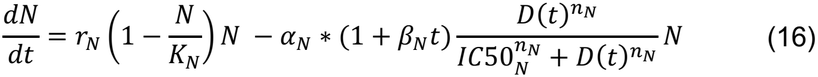

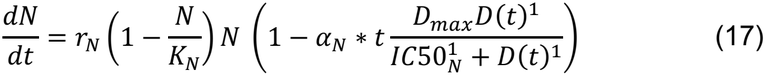

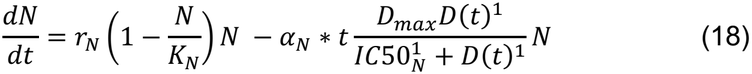

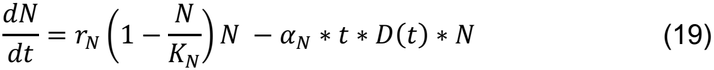

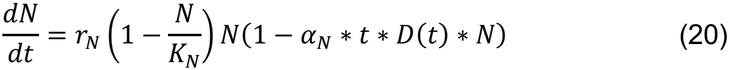

where *α_N_* is the probability of cell kill due to cisplatin treatment (dimensionless), *β_N_* is treatment delay term (dimensionless), *IC*50*_N_* is the short-term or instantaneous inhibitory concentration that results in 50% viability of the population (in units of µM), *n_N_* is the Hill coefficient that allows for changes in the treatment curve shape (dimensionless), *D_max_* is the maximum short-term inhibitory concentration (in units of µM) that results in <5% viability in the cells, and *d_N_* is the rate constant for spontaneous death in the system (in units of day^-1^). *D*(*t*) is the cisplatin concentration given to the system (in units of µM), which is assumed to be constant at all times, since treated media is being replaced every other day.

#### Sensitive and resistant co-culture models

Once the growth and treatment terms were parameterized and the most-parsimonious model was selected, the co-culture model was established using the principles from Lotka-Volterra competition and assuming identical (equal to 1) inter- and intra-species competition between sensitive and resistant cells.^26^ The model also assumes that pre-existing resistance will be the only source of resistant dynamics and that no acquired resistance occurs.^40^ Once the co-culture model structure was established, the no-treatment and long-term IC50 cisplatin-treated co-culture data were used to estimate for a shared carrying capacity (*K_s_*_ℎ*ared*_, in cells/mL).

#### Fibroblast effects

The fibroblast counts under no-treatment and cisplatin-treated (at the long-term IC50 of Tyk-nu cells) conditions were used separately to parameterize growth rate constants and carrying capacities for TCAFs, assuming linear density-dependence described by logistic growth captured in Equation 21:

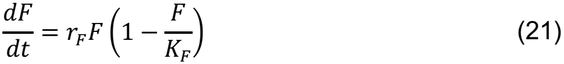

where F(t) is the fibroblast population size at time t, *r_F_* is the growth rate constant of the fibroblast population (in day^-1^), and *K_F_* is the carrying capacity of the fibroblast population (cells/mL). The individual growth rates measured under no-treatment and cisplatin-treated conditions, including their 95% CIs, were compared using an unpaired t-test. If the test showed no significant differences, the datasets were combined to perform parameter estimation.

The final Tyk-nu co-culture mathematical model was expanded to include the effects of fibroblast-conditioned media on the populations. Two different model structures were considered: Model A described by Equations 22 and 23 captured the fibroblast population affecting cancer cell growth linearly, as an added or subtracted term in the sensitive and resistant equations; and

Model B described by Equations 24 and 25 show the fibroblast population as a competition term affecting the carrying capacity term in the model:

| **Model A** |  |
|---|---|
| $\frac{dS}{dt} = r_S S \left(1 - \frac{S + R}{K_{shared}}\right) - treatment\ term * \ q_S(F) \pm \ \beta_S F$ | (22) |
| $\frac{dR}{dt} = r_R R \left(1 - \frac{R + S}{K_{shared}}\right) - treatment\ term * \ q_R(F) \pm \ \beta_R F$ | (23) |
| **Model B** |  |
| $\frac{dS}{dt} = r_S S \left(1 - \frac{S + R \pm \beta_S F}{K_{shared}}\right) - treatment\ term * q_S(F)$ | (24) |
| $\frac{dR}{dt} = r_R R \left(1 - \frac{R + S \pm \beta_R F}{K_{shared}}\right) - treatment\ term * q_R(F)$ | (25) |

Here *β_S_* and *β_R_* (dimensionless) represent the effects of fibroblasts on the sensitive and resistant population growth; *q_S_* and *q_R_* are drug-effect attenuation factors representing fibroblast-mediated cisplatin protection of sensitive and resistant cells and were modeled as *q_S_* = 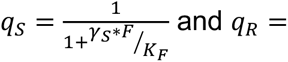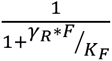 respectively, where *γ_S_* and *γ_R_* are positive dimensionless parameters controlling the strength of fibroblast-protection; F(t) is the fibroblast population size at time t; and *K_F_* is the carrying capacity of the fibroblast population (cells/mL). These drug-effect attenuation terms are dependent on fibroblast abundance at a given time, such that increasing the fibroblast population decreases the drug-effect attenuation term and thus reduces cisplatin-induced cell killing. For both models A and B, the parameters *β_S_*, *β_R_*, *γ_S_* and *γ_R_* were estimated unless otherwise stated based on identifiability results. To fit these dimensionless parameters, no-treatment conditions and cisplatin-treated (at the long-term IC50) sensitive and resistant co-culture data under TCAF-conditioned media was used.

#### Model parameterization and selection criterion

We employed accepted best practices in mathematical and statistical methods to select and analyze the mathematical models.^41^ Model parameterization was performed in MATLAB (version R2025b) using the global optimization algorithm MultiStart. The MultiStart function ran with 200 starts and a nonlinear least-squares solver (lsqnonlin), which identified multiple local minima based on a minimum sum of squares between experimental and model estimated curve points from various starting points to converge on the global minimum optimal solution. Parameter uncertainty for each parameter of the most-parsimonious model was quantified with the 95% CI derived from the Jacobian of the least-squares objective at the optimum set of parameters, using the MATLAB function nlparci. Model fit was also assessed using the coefficient of determination R^2^, which quantifies the proportion of variance in the observed data that is explained by the model with the estimated parameters. This coefficient ranges from 0 to 1, where higher values indicate that the model predictions explain more of the variability of the data.

The most-parsimonious structure was selected at each stage based on evaluation of the Bayesian information criterion (BIC).^42^ BIC accounts for the sum of squared residuals, the number of data points as well as the number of parameters, resulting in higher penalization for model structures with more parameters. BIC values were calculated independently for each dataset and compared across models. The models with the lowest sum of BIC values across datasets were selected as the most parsimonious. For example, three different BICs were calculated for each cisplatin-treated dataset (IC25, IC50, and IC75) and the sum of those BIC values was used to compare across models.

Initially, no-treatment mono-culture data was fit to Equations 1 and 2. Once the most-parsimonious model was determined, the parameters estimated for those conditions were kept fixed and the cisplatin-treated mono-culture data was used to estimate the treatment parameters in Equations 3 through 20. The most-parsimonious cisplatin-treated model was then determined, and both the no-treatment and cisplatin-treated parameters were kept fixed to estimate the shared carrying capacity in the co-culture model using the no-treatment and cisplatin-treated co-culture data. Lastly, the sensitive and resistant co-culture no-treatment and cisplatin-treated (at the long-term IC50) under fibroblast-conditioned media data was used to estimate fibroblast effects for both models A and B. For all the possible models tested, BIC values were calculated and the model with the lowest sum of BIC values was selected as the most parsimonious.

#### Sensitivity analysis

To determine the most-influential parameters, defined as those whose changes in value produce the greatest changes in model output values, we performed sensitivity analysis in the Tyk-nu model without and with fibroblasts. The Sobol’ method described by Saltelli et al. was adjusted to use with our specific final model.^43^ Each of the parameters in the final models were evaluated as well as the initial proportion of sensitive (S_0_) and resistant (R_0_) cells for the Tyk-nu model without TCAFs, and S_0_, R_0_, and the initial proportion of fibroblasts (F_0_) for the Tyk-nu model with TCAFs. A range between 50% and 150% of the nominal parameter values and 100,000 base samples were used to determine first-order and total Sobol’ indices for both no-treatment and treated conditions to consider the different model structures. A 1:1 ratio of sensitive to resistant cells (20,000 sensitive cells and 20,000 resistant cells) for the model without TCAFs and 10,000 fibroblasts cells in the model with TCAFs was set as initial conditions and the sum of sensitive and resistant cells was considered as the quantity of interest for both models.

#### Identifiability analysis

To determine which parameters can be estimated with the final model structure and data provided, we performed identifiability analysis using the open-source software GenSSI.^44^ This software uses Lie derivatives to generate equations to test for independence. Structural identifiability was performed using all the parameters from the final Tyk-nu co-culture model both without and with TCAFs but also using different subsets of the most-influential parameters determined from sensitivity analysis, to find a combination of parameters that was structurally identifiable. The number of derivatives to evaluate varied for the set of parameters tested. Results were visualized with interaction plots showing co-variability of pairs of influential parameters on output of interested as developed by Adams et al.^45^

#### Treatment simulations

The final parameterized Tyk-nu model without TCAFs simulated the following scenarios: a no-treatment regimen, continuously treated at MTD, and several AT regimens attempting to delay the dominance of cisplatin-resistance. The treatment schedules were tested for 21 days, similar to the first cisplatin treatment cycles received by patients clinically.^27,28^ Different initial ratios of sensitive to resistant cells were also evaluated including 99.9/0.1, 95/5, 85/15, and 75/25, always assuming a proportion of intrinsic resistance present within the tumor.

To determine the MTD, we calculated the IC15 (inhibitory concentration resulting in 85% viability) on a kidney cell line since the kidneys are the main organs affected by cisplatin toxicity. It has been shown that there is a 15-30% post-treatment decline in kidney function in ovarian cancer patients.^30–32^ We aimed to simulate this phenomenon and selected the cisplatin concentration that corresponded to the IC15 on a kidney cell line. Qui et al. reported the viability percentages post CCK-8 assay for the human kidney cell line HK-2 under different cisplatin concentrations.^29^ We replicated a dose-response curve in GraphPad and determined the IC15 from the plot. Concentrations for the different treatment regimens varied from 0 µM to the MTD identified.

In addition to no-treatment and continuous treatment at MTD simulations, three different AT schedules were also considered. Treatment dosages for AT schedules were evaluated every 24 hours and changed depending on total population growth between those 24-hour time points based on a defined threshold. If the threshold for a certain AT regimen was set to 0.5 then the regimen evaluated cisplatin dose adjustments if the cell population changed by 50% from the previous time point. Multiple thresholds were tested to show AT effectiveness depended on these population change thresholds. Adaptive therapy 1 (AT 1), a dose-modulating schedule, increased cisplatin dose by 0.25 µM if the population increased by a certain threshold and decreased cisplatin dose by 0.25 µM if the population decreased or didn’t increase by the defined threshold. Adaptive therapy 2 (AT 2), another dose-modulating schedule, increased cisplatin dose by 0.25 µM if the population increased by a certain threshold, decreased cisplatin dose by 0.25 µM if the population decreased at all, but kept the cisplatin dose constant if the population stayed the same or didn’t increase by the defined threshold. Adaptive therapy 3 (AT 3), a dose-skipping schedule, alternated cisplatin doses between 0 µM and the MTD, so if the population increased by a certain threshold, then the treatment stayed at the MTD, while if the population decrease or didn’t increase by the defined threshold, the cisplatin dose would be set to 0 µM. Lastly, we tried a bang-bang on/off schedule that oscillated between 0 µM and the MTD alternating every 24 hours.

The effectiveness of all these schedules was evaluated based on (i) the number of days that dominance of resistant cells was able to be delayed, (ii) the reduction on daily cisplatin average delivered to the system compared to MTD treatment, and (iii) number of days that it took the total population to reach carrying capacity compared to a no-treatment schedule (defined as the first time point at which the increase in total population between successive time points fell below 0.5% of the previous value).

Treatment schedules were also simulated for the Tyk-nu model with TCAFs for a 75/25 sensitive to resistant cell proportion to evaluate a scenario with a higher resistant initial population. No-treatment, continuous treatment at the MTD, AT1, and the bang-bang on/off schedules were simulated for the model of sensitive, resistant and fibroblast cells and these were compared to the effectiveness of these schedules in the absence of fibroblasts.

## Data availability

All data generated and analyzed during this study are included in this published article, its supplementary information files, or alongside the code.

## Code availability

The underlying code for this study is available in GitHub and can be accessed via this link: https://github.com/mcfefa/OvCa-Pop-Dynamics.

## Acknowledgements

The authors thank Julia Griffin, Kadin El Bakkouri, and Kiana Tse for helpful insights while this work was under development. This work was in part supported by funding from the National Institutes of Health (NIH) by the NIH National Center for Advancing Translational Sciences (NCATS) under award KL2TROO1429. Research reported in this publication was supported by the UF Health Cancer Institute, supported in part by state appropriations provided in Fla. Stat. § 381.915 and the National Cancer Institute of the NIH under Award Number P30CA247796. The content is solely the responsibility of the authors and does not necessarily present the official views of the NIH or the State of Florida.

During the preparation of this work, the authors used NaviGator Chat by the University of Florida to improve the language, readability, and grammar of the manuscript. After using this tool, the authors reviewed and edited the content as needed and take full responsibility for the final content of the publication. Icons for some figure panels were created using BioRender©.

## Author contributions

Conceptualization: ADPH, HM, MCF-F; Data Curation: ADPH; Formal Analysis: ADPH, ALL; Funding acquisition: MCF-F; Investigation: ADPH, ALL; Methodology: ADPH, KA; Project administration: MCF-F, HM; Resources: MCF-F; Software: ADPH, KA; Supervision: MCF-F, HM; Visualization: ADPH; Writing – Original Draft: ADPH, MCF-F; Writing – Review & Editing: ADPH, ALL, KA, HM, MCF-F

